# Genotype D1.1 highly pathogenic avian influenza H5N1 viruses show pathogenicity but no transmission in Syrian hamsters

**DOI:** 10.64898/2026.12.02.770940

**Authors:** Arthur Wickenhagen, Shane Gallogly, Jonathan E. Schulz, Franziska K. Kaiser, Trenton Bushmaker, Sarah van Tol, Missiani Ochwoto, Amanda Zelkoski, Jessica Prado-Smith, Craig Martens, Greg Saturday, Neeltje van Doremalen, Julia Rebecca Port, Emmie de Wit, Reshma Koolaparambil Mukesh

## Abstract

Highly pathogenic avian influenza H5N1 viruses continue to pose a significant threat to animal and public health worldwide. In the U.S., H5N1 clade 2.3.4.4b viruses of genotypes B3.13 and D1.1 have caused widespread outbreaks in poultry, independently spilled over from wild birds into dairy cattle, and resulted in sporadic human infections. To date, the HPAI H5N1 D1.1 genotype has been associated with several severe human infections in North America, including two fatal cases. Characterizing the pathogenicity and transmissibility of this genotype is essential for evaluating its zoonotic and pandemic risk. In this study, we assessed the replication, pathogenicity, tissue tropism, and transmission efficiency of two human-derived HPAI H5N1 D1.1 genotype viruses with distinct mammalian-adaptive mutations using the Syrian hamster model. We studied two isolates: one isolated from a severe human case in Wyoming, and one isolated from a mild case characterized by conjunctivitis in Nevada. *In vitro*, both viruses exhibited temperature-sensitive replication in hamster airway epithelial cells, replicating more efficiently at 37 °C than at 33 °C. *In vivo*, intranasal inoculation resulted in pathogenicity and comparable respiratory tract shedding. Severity of disease was associated with increased viral shedding, systemic virus dissemination, elevated cytokine and chemokine responses and respiratory dysfunction. Altered breathing patterns associated with disease progression did not result in increased viral shedding into the air. Despite robust viral shedding in oral swabs, D1.1 H5N1 viruses did not transmit between Syrian hamsters through either direct-contact or airborne exposure, consistent with the limited transmission observed following zoonotic H5N1 infections in humans.

## Introduction

The ongoing global spread of highly pathogenic avian influenza virus (HPAIV) H5N1 has expanded beyond avian hosts to infect multiple mammalian species, raising concerns about its zoonotic and pandemic potential^1^. Following the introduction of clade 2.3.4.4b H5N1 viruses into North America in late 2021, multiple novel H5N1 genotypes emerged through reassortment with endemic North American low-pathogenicity avian influenza (LPAI) viruses^2^. Among these, the B3.13 and D1.1 genotypes have received particular attention due to their widespread circulation and association with the multistate dairy cattle outbreaks reported across the United States since 2024^3^.

Both genotypes caused sporadic human infections resulting from direct exposure to infected poultry or dairy cattle^4,5^. The D1.1 genotype emerged in the Pacific Flyway in late 2024 and rapidly spread across North America^6^. Human infections with the D1.1 genotype have resulted in severe and fatal outcomes^7–10^. In December 2024, the first fatal human H5N1 case reported in the Americas occurred in Louisiana, USA, involving an adult with underlying medical conditions and exposure to backyard poultry; subsequent genomic analyses identified the infecting virus as the D1.1 genotype^9^. In March 2025, a 3-year-old child in Mexico died following infection with the same genotype^8^. Additional severe D1.1-associated cases included a critically ill adolescent in British Columbia, Canada, with no known animal exposure, and an older woman in Wyoming, USA, with underlying health conditions whose infection was likely linked to direct contact with infected poultry^7,10^. Similar to the B3.13-associated dairy cattle outbreak, D1.1 viruses have also been linked to multiple cases of conjunctivitis among dairy farm workers^11,12^. Together, these events point to the continued zoonotic potential and public health significance of the D1.1 genotype. Despite increasing detection of D1.1 H5N1 viruses in avian and mammalian hosts, the pathogenic and transmission potential of these viruses and the underlying mechanisms in mammalian systems remain incompletely understood.

To better understand the risk posed by contemporary D1.1 H5N1 viruses, we assessed the replication, pathogenicity, virus shedding, tissue tropism, host immune responses, and transmission potential of two human-derived isolates in the Syrian hamster model. One virus was recovered from a dairy farm worker in Nevada who developed conjunctivitis (A/Nevada/10/2025, designated as Nevada), whereas the other originated from an older woman in Wyoming hospitalized with severe respiratory disease (A/Wyoming/01/2025, designated as Wyoming)^10,12^. Our findings indicate that although contemporary D1.1 viruses can cause severe disease and robust shedding in hamsters, no detectable transmission was observed through either direct-contact or airborne routes, providing valuable data for risk assessments of influenza viruses with pandemic potential.

## Results

### The Wyoming isolate replicates faster than the Nevada isolate in hamster respiratory epithelial cells

Sequence comparison of the Nevada and Wyoming isolates showed amino acid differences across multiple viral gene segments (Figure 1A). Multiple amino acid substitutions were found in most viral proteins, while nucleoprotein (NP), non-structural protein 1 (NS1) and nuclear export protein (NEP) remained identical between the two isolates. The Nevada isolate had the PB2-D701N substitution, whereas the Wyoming isolate had the PB2-E627K substitution, both of which have been independently associated with enhanced replication and virulence in mammalian hosts^13–16^.

**Figure 1.**
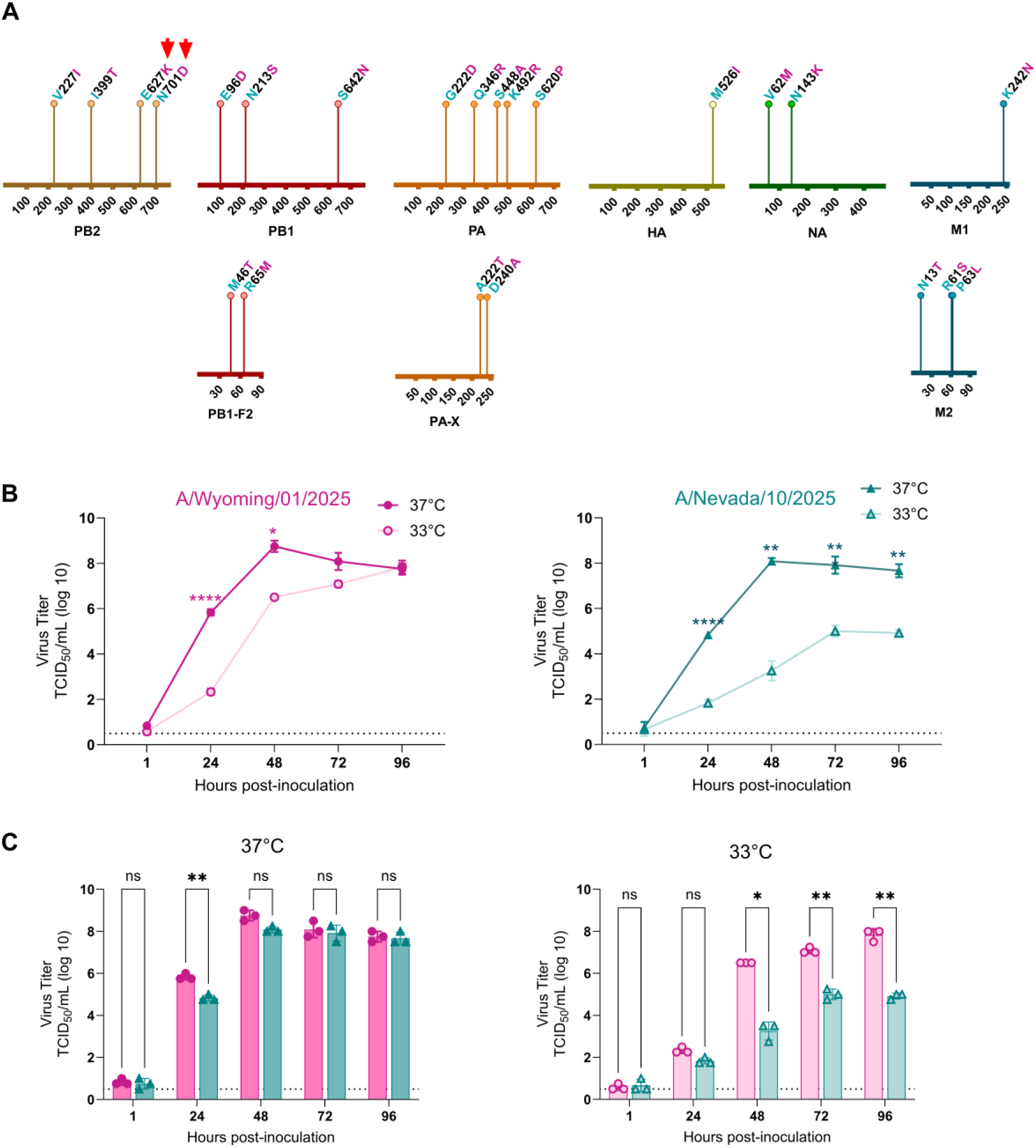
Different replication of genotype D1.1 HPAI viruses in hamster airway epithelial cells. **(A)** Amino acid substitutions in each viral protein between the isolates are shown. Amino acids in Nevada and Wyoming isolates are indicated in teal and pink, respectively. Known mammalian adaptation-associated substitutions are highlighted with red arrows. (**B, C)** Growth kinetics to assess temperature sensitivity of Wyoming and Nevada H5N1 viruses in hamster tracheal and bronchial epithelial cells at 37°C and 33°C. Cells were inoculated at 0.001 MOI, and supernatants were collected at different time points post-inoculation. Virus titers were determined and represented as log10 transformed values of TCID₅₀/mL (B). Statistics were performed using the Two-way ANOVA with Sidak’s multiple comparison test. Data are presented as mean with error bars indicating standard deviation (C). p-value <0.05, indicated where significant. ns=not significant, *P < 0.05; **P < 0.01; ****P < 0.0001.

To evaluate the replication fitness of these isolates in hamster respiratory tract, we inoculated primary tracheal and bronchial epithelial (HTB) cells with each virus at a multiplicity of infection (MOI) of 0.001 and monitored viral replication at two temperatures, 33°C and 37°C. Both viruses exhibited temperature sensitivity, with significantly higher virus replication observed at 37°C than at 33°C. This temperature-dependent effect was more pronounced for the Nevada isolate than for the Wyoming isolate (Figure 1B). At 37°C, both viruses reached peak virus titers at 48 hours post-infection (hpi), followed by a decline. A significantly higher virus titer was observed for the Wyoming isolate compared to the Nevada isolate at 37°C and 24 hpi, indicating faster replication of this isolate (Figure 1C). This difference was even more pronounced at 33°C, where the Wyoming isolate replicated to higher titers than the Nevada isolate at 48, 72, and 96 hpi (Figure 1C).

Thus, although both isolates exhibited temperature sensitivity, the Wyoming isolate replicates faster than the Nevada isolate at both temperatures.

### Pathogenicity and comparable shedding for both isolates in Syrian hamsters

To assess pathogenicity, we inoculated Syrian hamsters (n=6 per group) intranasally (i.n.) with 10^4^ TCID_50_ of each isolate (Figure. 2A). Weight and clinical signs of disease were monitored daily for 10 days. Oropharyngeal and nasal swabs were collected daily for 8 days to assess shedding of the virus. Blood samples were collected at 21 dpi.

**Figure 2.**
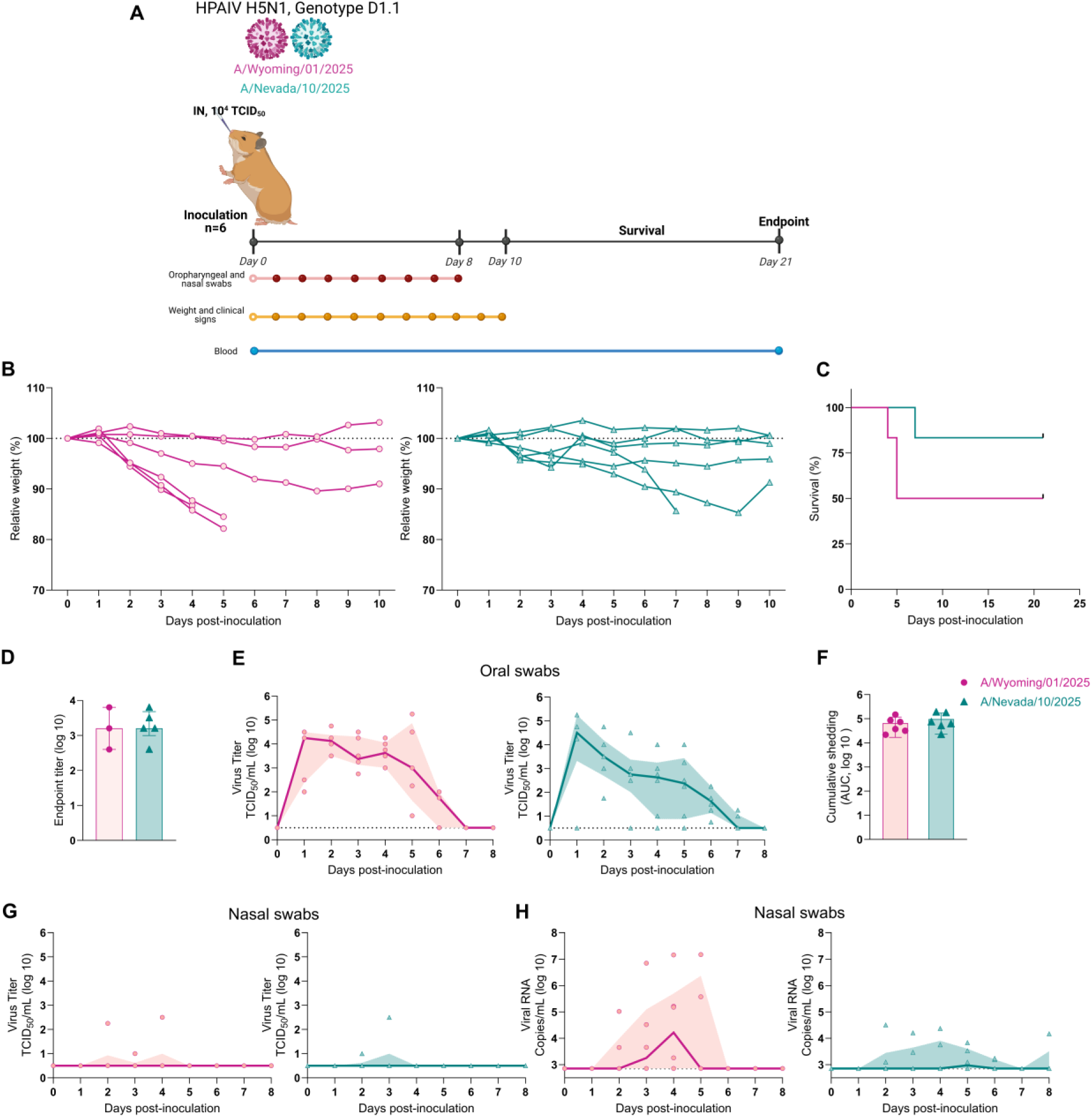
Pathogenicity and productive infection of Syrian hamsters with D1.1 HPAI Viruses. **(A)** Schematic of experimental design. Syrian hamsters (n=6 per group) were inoculated intranasally with 10⁴ TCID₅₀ of either Wyoming or Nevada isolates in 40 µL of sterile DMEM. Animals were monitored daily for weight loss for 10 dpi, and survival up to 21 dpi. Oropharyngeal and nasal swabs were collected daily for 8 days. **(B)** Relative percent body weight changes until 10 dpi **(C)** Kaplan-Meier survival curves. Survival proportions were compared using the Log-rank (Mantel-Cox) test. **(D)** Endpoint titers of humoral IgG anti-H5 HA responses in surviving animals (Wyoming n= 3, Nevada n= 5) at 21 dpi by ELISA. Data shown as scatter dot plot with individual data points **(E, F)** Quantification of infectious HPAIV H5N1 in oropharyngeal swabs and corresponding AUC analysis. **(G)** Virus titers in nasal swabs. **(H)** Viral RNA levels in nasal swabs. For E, G, and H, individual data points are shown. The solid line represents the median, and the shaded bands indicate the interquartile range. For panel F, data are presented as a scatter dot plot with individual data points; the solid line represents the mean, and the error bars indicate the 95% confidence interval.

Clinical signs of disease, including ruffled fur, hypoactivity, open-mouth breathing, and respiratory distress, were observed from 2 days post inoculation (dpi) onward in some animals of both groups. In the Wyoming group, 4 of 6 animals exhibited progressive weight loss (Figure 2B). Three of these animals met endpoint criteria on 4 and 5 dpi, whereas the fourth animal survived despite initial weight loss (Figure 2C). In the Nevada group, many animals showed weight loss and signs of disease, but only one animal reached endpoint criteria on 7 dpi (Figure 2B, C). Overall, no statistically significant difference in survival was observed between the two groups (Figure 2C). All surviving animals seroconverted, as determined by ELISA (Figure 2D).

Virus shedding was assessed using oropharyngeal and nasal swabs. Infectious virus was detected in oropharyngeal swabs from 1 to 6 dpi for Wyoming and 1 to 7 dpi for Nevada inoculated animals (Figure 2E). Peak shedding occurred between 1 and 2 dpi and declined over time. Cumulative virus shedding assessed by area under the curve (AUC) analysis from oral swabs revealed no significant difference between the groups (Figure 2F). Infectious virus was detected in nasal swabs from two animals in each group. (Figure 2G). Viral RNA was detected in nasal swabs from 5 animals in both groups at different days although the levels were different between the two viruses (Figure 2H). Overall, infection with both isolates resulted in pathogenicity and comparable viral shedding.

### No detectable direct contact or airborne transmission of both Wyoming and Nevada isolates in Syrian hamsters

To assess transmission, eight donor hamsters were inoculated i.n. with either the Wyoming or Nevada isolate at a dose of 10^4^ TCID_50_. Next day, one naïve direct-contact sentinel and one naïve airborne sentinel were introduced into each transmission cage containing one donor animal (Figure 3A). After a transmission window of 48 hours, all animals were separated into individual cages. Body weight and clinical signs were monitored, and oropharyngeal and nasal swabs were collected through 7 days post-exposure (dpe). Donor animals were euthanized at 4 dpi, and blood and tissue samples were collected for subsequent analyses. Sentinel animals were monitored for 21 dpe, after which blood samples were collected to assess seroconversion (Figure 3A).

**Figure 3.**
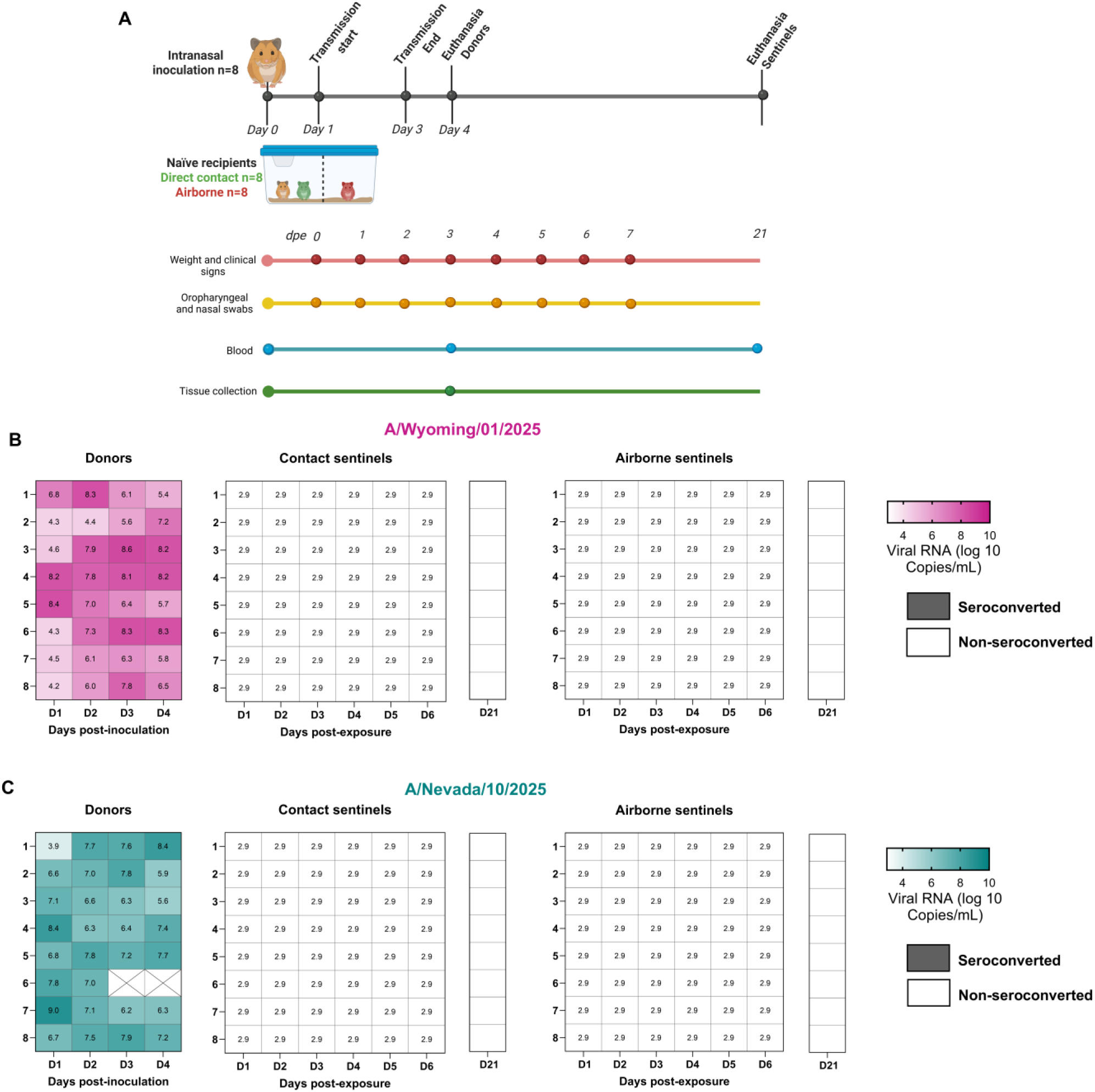
No detectable direct contact or airborne transmission of the Wyoming and Nevada isolates in Syrian hamsters. **(A)** Outline of transmission study. Donor hamsters (n=8 per group) were inoculated i.n. with 10⁴ TCID₅₀ of either Wyoming or Nevada HPAIV H5N1 isolates. At 1 dpi of donor animals, naïve sentinel animals were introduced into the transmission cages to assess virus transmission via either direct contact (n=8 per transmission group) or airborne exposure (n=8 per transmission group). Transmission was evaluated based on detection of viral RNA in oropharyngeal swabs and seroconversion at 21 dpi. Donor animals were euthanized on 4 dpi, tissues and blood samples were collected for evaluating systemic involvement and cytokine, chemokine analysis respectively. **(B, C)** Oral shedding kinetics of viral RNA and transmission results following infection with A/Wyoming/01/2025 and A/Nevada/10/2025. Heatmaps show viral RNA levels in oral swab samples collected from donor animals on days 1-4 post inoculation and from direct-contact and airborne sentinel animals on days 1-6 post exposure. Seroconversion was assessed at 21 dpe. Viral RNA levels are shown as log_10_ Copies/mL, with color intensity corresponding to viral RNA concentration. Limit of detection was 2.9 log_10_ Copies/mL.

All donor animals in both groups shed high levels of viral RNA in oral swabs throughout the transmission window (Figure 3B, C). Corresponding to the viral RNA, infectious virus was also found to be high in donor animals (Supplementary figure 1A). Nasal swabs were collected to determine viral shedding via the nasal route. Viral RNA was detected in all animals except one in the Nevada group, whereas infectious virus was recovered from three animals in the Wyoming group and two animals in the Nevada group (Supplementary figure 1B). One donor animal in the Nevada group succumbed to infection at 3 dpi (Figure 3C). Despite robust shedding by donor animals, viral RNA was not detected in swabs collected from either direct-contact or airborne sentinel animals at any time point (Figure 3B, C). Consistent with these findings, influenza virus-specific antibodies were below the limit of detection in sera collected from sentinel animals at 21 dpe, indicating that neither the Wyoming nor the Nevada isolate transmitted to sentinels under the tested conditions.

### Systemic replication and infection-associated pathology in tissues of donor animals

To compare the ability of these isolates to cause systemic disease, we collected tissue samples including nasal turbinates (NT), trachea, lungs, spleen, kidney, liver, and brain samples on 4 dpi from the eight donor animals in each group. Although both isolates replicated in the respiratory tract, the amount of virus in each tissue varied between animals (Figure 4A). Four animals in the Wyoming group and two animals in the Nevada group had infectious virus in the NT, trachea and lungs. The remaining animals in each group had infectious virus either in one tissue or two tissues from the respiratory tract. In addition, virus dissemination to extrapulmonary tissues, including the spleen, kidney, liver, and brain, was detected in animals infected with either isolate (Figure 4A). Marked heterogeneity in infection was observed among donor animals within each group. The animals that had less virus in the respiratory tract also had no systemic spread, whereas the animals that had high amount of virus in the respiratory tract also displayed systemic dissemination of virus into multiple extrapulmonary tissues.

**Figure 4.**
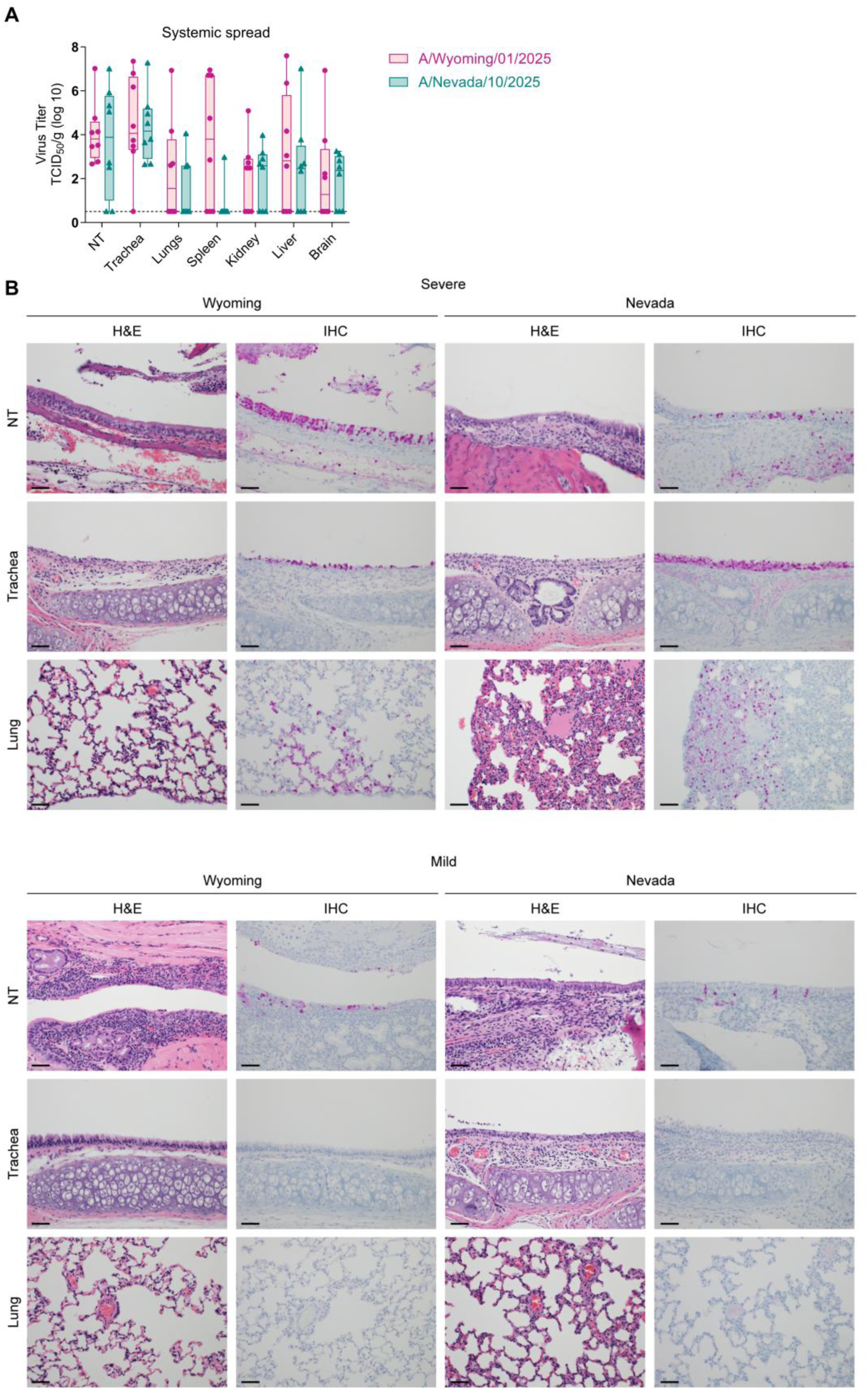
Systemic replication and infection-associated pathology in respiratory tract tissues of donor animals. **(A)** Virus titer in tissues at 4 dpi. Limit of detection was 0.5 log_10_ TCID_50_/g. Statistical significance was assessed using Two-way ANOVA with Sidak’s multiple comparison test and no p-values <0.05 were found. **(B)** Representative images of hematoxylin and eosin-stained (H&E) and immunohistochemistry (IHC) to detect influenza A virus nucleoprotein of nasal turbinates (NT), trachea, and lung tissues of donor animals that had mild and severe disease at 4 dpi. Magnification and scale bars: NT: 400×, bar = 20 µm, Trachea: 200×, bar = 50 µm, and Lungs: 200×, bar = 50 µm.

Based on the weight loss and virological parameters, three animals in the Wyoming group and two animals in the Nevada group clearly displayed severe disease phenotypes at 4 dpi. These animals were categorized as the severe disease group, while the remaining animals were categorized as the mild disease group. Tissues were further evaluated for viral infection and associated pathology. Histopathology and immunohistochemical analyses were performed on nasal turbinate, trachea, lung, kidney, spleen, liver and brain tissues collected from donor animals at 4 dpi. Histopathological analysis showed that both the Wyoming and Nevada isolates primarily targeted the upper respiratory tract URT), with variable extension into the lower respiratory tract (LRT) and selected extrapulmonary tissues (Figure 4B and Supplementary table 1). In the NT, both groups exhibited epithelial necrosis and mild neutrophilic rhinitis. Tracheal changes in both groups consisted of mild to moderate epithelial degeneration and necrosis, accompanied by subacute inflammation. Pulmonary pathology was limited in animals from both groups, mild neutrophilic bronchiolitis, interstitial pneumonia and increased alveolar leukocytes were found in two animals from the Nevada group but not in the Wyoming group. No histopathological changes were found in the kidneys or brain of any animals from both groups. Extrapulmonary pathology was detected mainly in the spleen and liver. Three of eight animals in the Wyoming group had moderate to marked neutrophilic splenitis with follicular lymphocytolysis with one of eight animals in the Nevada group showing lesions. Hepatic pathology was composed of mild-moderate neutrophilic hepatitis with hepatocellular necrosis in three of eight animals in the Wyoming group compared to one of eight in the Nevada group.

Immunohistochemical evaluation for anti-influenza A nucleoprotein confirmed that animals with severe disease had high virus antigen in the upper and LRT tissues (Figure 4B), whereas in animals with mild disease, virus antigen was mainly restricted to the URT and to a lower level in the trachea. Viral antigen was consistently detected in the respiratory epithelium of the nasal turbinates in both groups, with additional staining of the olfactory epithelium in several animals. Tracheal epithelial cells demonstrated antigen labeling, with many animals exhibiting high immunohistochemistry scores from both groups (Supplementary Table 1). Within the lungs, viral antigen was detected primarily in alveolar macrophages, bronchiolar epithelial cells, and pneumocytes. Outside the respiratory tract, influenza A virus antigen was detected within splenic macrophages in all animals. In the liver, antigen was detected in hepatocytes and Kupffer cells. Minimal antigen was identified in the kidneys and brain, with only occasional positive animals observed. Overall, the IHC results were consistent with the virological data, revealing tissue-specific pattern of virus antigen distribution with considerable variation between animals in each group (Supplementary Table 1).

### Increased cytokine and chemokine responses following D1.1 HPAIV H5N1 infection in animals with severe disease

We also evaluated serum cytokine and chemokine levels, including IL-2, IL-4, IL-6, IL-10, IFN-γ, MCP-1, MIP-1α, TNF-α, and VEGF, in donor animals at 4 dpi. Animals with severe disease showed elevated levels of multiple cytokines and chemokines. Animals 3, 4, and 6 in the Wyoming group and animals 1 and 7 in the Nevada group showed increased levels of various cytokines and chemokines (Figure 5A, 5B, Supplementary Table 2). Elevated cytokine and chemokine responses were restricted to severely affected animals in both groups, suggesting that this phenotype is associated with disease severity rather than viral isolate.

**Figure 5.**
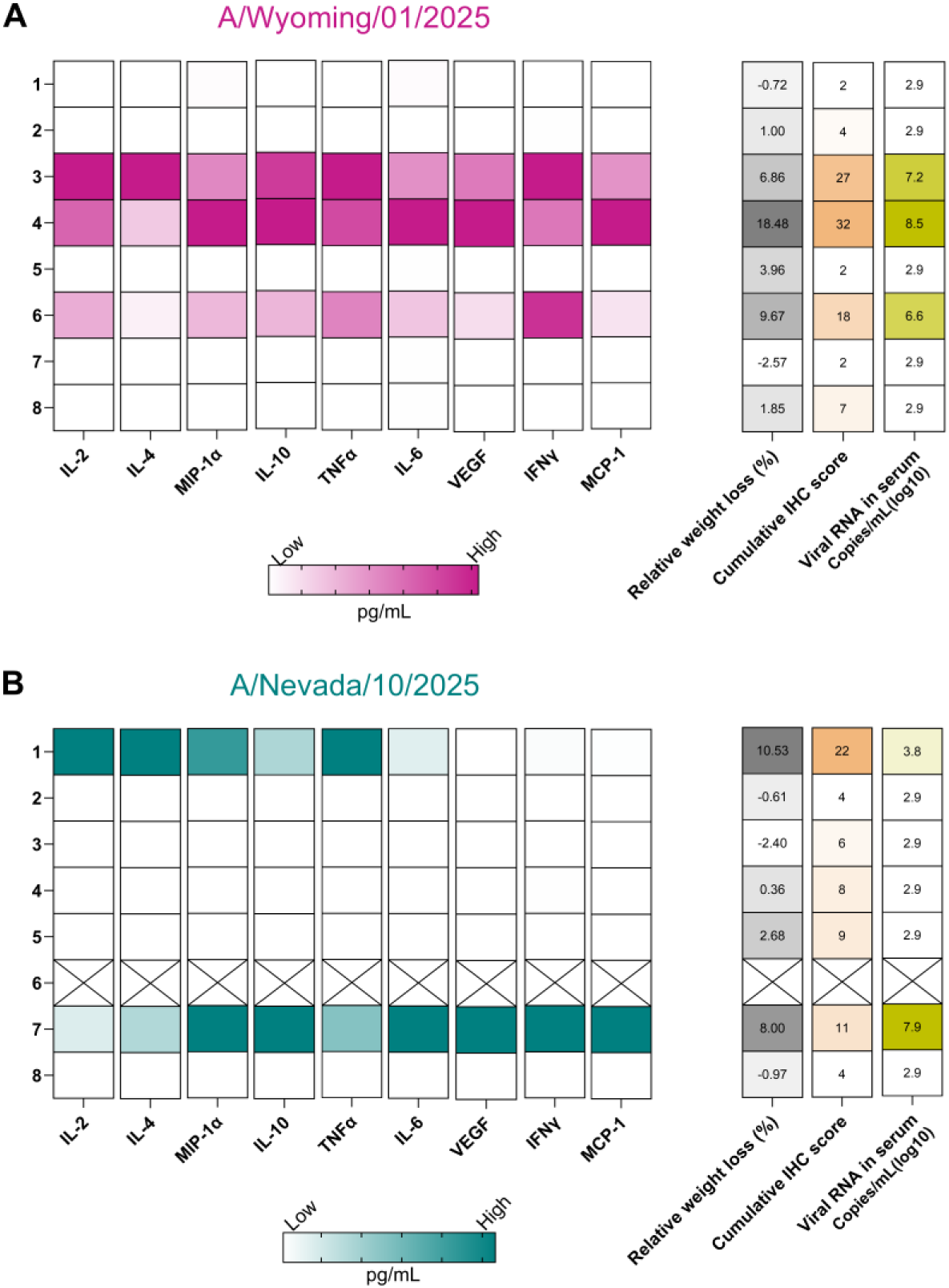
Increased cytokine and chemokine responses following D1.1 HPAIV H5N1 infection in animals with severe disease. **(A, B)** Cytokine/Chemokine responses in sera collected from individual donor animals at 4 dpi. Color intensity shows the magnitude of cytokine levels relative to the corresponding cutoff and should not be compared quantitatively between different cytokines. Animal 6 in the Nevada group succumbed to disease at 2 dpi and serum sample could not be collected. The individual values for each cytokine and chemokine are provided in Supplementary Table 2. Relative percent weight loss, cumulative IHC score of the presence of viral antigen in NT, trachea, lungs, spleen, kidney, liver and brain, and viral RNA levels in sera collected at 4 dpi are shown alongside the cytokine and chemokine data to indicate the disease severity of individual animals. Viral RNA levels were measured by RT-qPCR and the limit of detection was 2.9 log_10_ Copies/mL.

### Altered breathing pattern caused by D1.1 infection does not result in increased shedding of virus into the air

Despite robust viral shedding in swab samples, transmission of D1.1 H5N1 viruses did not occur through either direct-contact or airborne routes in hamsters. A recent study in ferrets showed that infectious HPAI virus shedding into the air corresponds with mammalian transmissibility^17^. We therefore investigated whether the absence of transmission could be associated with limited release of virus into the air and whether physiological host factors might influence this process. We hypothesized that disease progression would alter breathing patterns and increase viral shedding in oral and nasal swabs, while limited release of virus into the air would restrict transmission. To test this hypothesis, we selected the Wyoming isolate, which showed a more pathogenic disease phenotype than the Nevada isolate. Sixteen hamsters were inoculated i.n. with 10⁴ TCID₅₀ of Wyoming isolate, and respiratory function was monitored by whole-body plethysmography for 7 days to characterize changes in breathing patterns during disease progression. Body weight, oral, and nasal swab samples were collected throughout the study to assess disease progression and viral shedding. Air samples were collected using our established air-sampling system to determine the presence of virus in the air.

Of the 16 animals, one succumbed to infection at 2 dpi, precluding complete longitudinal analysis. Six animals showed progressive weight loss and severe disease and reached endpoint criteria between 4 and 6 dpi (Figure 6A, Supplementary figure 2A). The remaining nine animals either maintained or progressively gained weight, with three showing a mild initial decline in body weight at 2-3 dpi followed by recovery. All six animals with progressive weight loss had significantly higher levels of viral RNA in serum samples collected at endpoint (4-6 dpi), whereas viral RNA was undetectable in day 7 serum samples from the remaining animals, with the exception of one animal with a low level of viral RNA (Supplementary Figure 2B).

**Figure 6.**
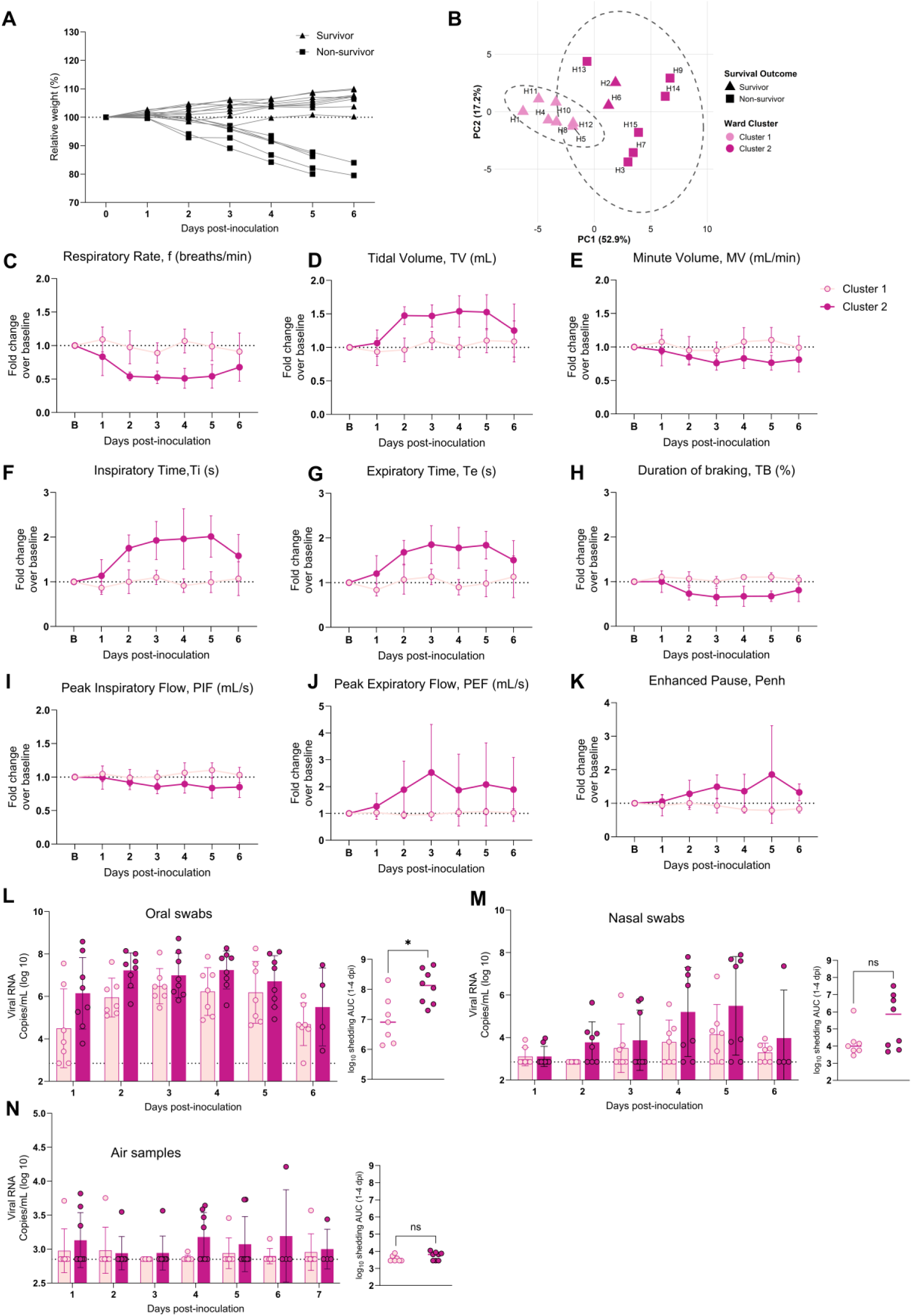
Altered breathing pattern caused by D1.1 HPAI H5N1 infection doesn’t result in increased virus shedding into the air. **(A)** Percent body weight changes following infection (n=16). Individual animal values are shown. **(B)** Principal component analysis (PCA) of standardized plethysmography parameters. PCA was performed using 32 standardized plethysmography measurements-Freq, TvB, MvB, Ti, Te, TB, PIF and PEF measured on days 1-4 from individual hamsters n=15 (H1-H15). PenH was excluded because it is a derived index calculated from other respiratory parameters. Independently of the PCA projection, hierarchical clustering was performed on the same standardized plethysmography matrix using Euclidean distance and Ward’s method (ward.D2), and the resulting dendrogram was cut to obtain two plethysmography-derived respiratory phenotype clusters. Axes show PC1 (52.9% of variance) and PC2 (17.2% of variance). Point shape indicates survival outcome (triangle, survivor [n = 9]; square, non-survivor reaching humane endpoint [n = 6]), and point color indicates unsupervised Ward hierarchical cluster assignment (light pink, Ward Cluster 1 [n = 7]; dark pink, Ward Cluster 2 [n = 8]). Dashed ellipses denote descriptive 95% t-distribution regions for each Ward cluster. (**C-E)** Primary respiratory parameters, including respiratory rate, tidal volume, and minute volume, measured at baseline (B) **(F-H)** Respiratory timing parameters, including inspiratory time, expiratory time, and duration of braking. **(I & J)** Flow-related parameters, including peak inspiratory flow and peak expiratory flow. **(K)** Enhanced pause (Penh), a derived respiratory index. Respiratory parameters were normalized to each animal’s pre-infection baseline and presented as fold change. Data are presented as mean ± SD. **(L-N)** Viral RNA levels in oral, nasal swabs and air samples. Data are presented as individual values with mean ± SD. *P < 0.05; ns=not significant. AUC values for compared between groups using a two-tailed Mann-Whitney U test.

To characterize changes in breathing patterns, whole-body plethysmography was performed. Respiratory rate (f), tidal volume (TV), minute volume (MV), inspiratory time (Ti), expiratory time (Te), duration of braking (TB), peak inspiratory flow (PIF), peak expiratory flow (PEF), and enhanced pause (Penh) were monitored throughout the study. Pre-infection measurements obtained on days -2, -1, and 0 were averaged for each animal to establish an individual baseline. To characterize multivariable respiratory variation, principal component analysis (PCA) and unsupervised hierarchical clustering were performed using plethysmography parameters collected at 1-4 dpi, excluding Penh. Penh was excluded because it is a derived index based on other respiratory parameters. PC1 and PC2 explained 52.9% and 17.2% of the total variance, respectively, with a cumulative explained variance of 70.0%. The Ward dendrogram was partitioned into two clusters, designated Cluster 1 and Cluster 2 (Figure 6B, Supplementary Figure 2C) to assess correspondence with the binary survival outcome. Cluster 1 comprised seven survivors, whereas Cluster 2 included all six animals that reached endpoints and two survivors. Animals in Cluster 2 showed a more severe respiratory phenotype than those in Cluster 1.

Whole body plethysmography results showed alterations in respiratory function parameters in animals in the two plethysmography clusters (Figure 6C-K). Animals in Cluster 2 showed reduced respiratory rate accompanied by increased tidal volume, while minute volume showed a modest downward pattern relative to Cluster 1 (Figure 6C-E). Inspiratory and expiratory times were prolonged, and duration of braking was reduced in Cluster 2 (Figure 6F-H). Peak inspiratory flow showed broadly similar trajectories between clusters, whereas peak expiratory flow was generally higher and more variable in Cluster 2 (Figure 6I & J). Enhanced pause (Penh), a derived respiratory index excluded from clustering, was also higher in Cluster 2 (Figure 6K). These respiratory profiles were evaluated descriptively as group means +/-dispersion , without post-hoc hypothesis testing.

To understand whether alterations in breathing parameters could contribute to increased viral shedding, we analyzed swab and air samples. Analysis of swab samples showed significantly increased cumulative viral RNA shedding via the oral route in animals with severe respiratory phenotype (Cluster 2) (Figure 6L). Although several animals in the Cluster 2 shed high levels of viral RNA via the nasal route, cumulative nasal shedding did not differ significantly between the two clusters (Figure 6M). Despite high viral RNA shedding through the oral and nasal routes, only relatively low levels of viral RNA were detected in air samples throughout the study, and no differences were found between animals with two clusters (Figure 6N). Together, these findings indicate that disease progression and altered breathing patterns may be associated with increased respiratory tract shedding; however, this was not accompanied by a corresponding increase in detectable virus in the air.

## Discussion

Despite reports of increasing HPAIV H5N1 infections in a wide range of mammalian species, the viral and host factors that determine the infection and transmission dynamics are still not fully understood. In this study, we used the Syrian hamsters to evaluate the pathogenicity, shedding, tissue tropism, and transmission of two clade 2.3.4.4b genotype D1.1 HPAI H5N1 viruses isolated from a mild and severe human case. Our findings demonstrate that these viruses are pathogenic in Syrian hamsters, cause weight loss, mortality and shedding. However, neither virus transmitted to naïve hamsters through direct contact or airborne exposure. Consistent with our findings, the D1.1 H5N1 virus A/Washington/239/2024 showed limited direct-contact transmission in ferrets, with only one of three recipients becoming infected ^18^. Another study in ferrets evaluating three clade 2.3.4.4b genotype D1.1 H5N1 viruses found that transmission efficiency varied among isolates. Although A/Washington/255/2024 and A/Cat/Texas/009022-007/2025 exhibited limited or no direct-contact transmission, A/Nevada/10/2025 spread efficiently to all three cohoused ferrets^19^. In contrast, no detectable direct-contact or airborne transmission of A/Nevada/10/2025 was observed in our hamster model.

Our previous study showed that clade 2.3.4.4b genotype B3.13 viruses exhibited limited transmission in hamsters via direct-contact and airborne routes^20^. Among the two B3.13 viruses tested, productive direct-contact transmission was observed only with the human-derived Texas isolate (A/Texas/37/2024), with transmission occurring in two of eight contact sentinels. In contrast, several B3.13 H5N1 viruses have demonstrated greater transmission efficiency in ferrets, particularly through direct contact, although respiratory droplet transmission has been variable among isolates^21–23^. Together with our previous characterization of genotype B3.13 viruses, these findings highlight genotype dependent differences in transmission phenotypes among contemporary clade 2.3.4.4b H5N1 viruses.

Temperature sensitivity is a well-recognized biological property of influenza A viruses that influence virus replication, tissue tropism, pathogenicity, host adaptation, and transmissibility^24^. The mammalian URT is cooler (∼32-34°C) than the LRT (∼37°C), whereas birds have a body temperature of 40-41°C^25,26^. Avian influenza viruses including H5N1 generally replicate efficiently at higher temperatures^24^. During adaptation to mammalian hosts influenza viruses often acquire mutations that enhance replication at lower temperatures of the URT, facilitating efficient virus shedding and transmission. The two viruses evaluated in this study had mammalian adaptive mutations in the PB2 segment including D701N or E627K, both of which have been associated with enhanced replication in mammals^27–30^. Nevertheless, both isolates exhibited reduced replication at lower temperatures in hamster tracheal and bronchial epithelial cultures, suggesting a temperature-dependent replication phenotype. Importantly, the Wyoming isolate containing PB2 627K replicated more efficiently at the lower temperature than the Nevada isolate with PB2 701N. Further studies are needed to determine whether this effect is due solely to the E627K substitution or whether other mutations also contribute to the observed phenotype.

Although both isolates were pathogenic in hamsters, disease severity varied among individual animals. Severe disease was accompanied by progressive weight loss, high viral loads in the respiratory tract, robust viral shedding and elevated cytokine and chemokine responses. Dysregulated production of pro-inflammatory cytokines has long been recognized as an important contributor to the pathogenesis of H5N1 infections in both humans and animal models^31–33^. While some hamsters developed severe disease, the majority showed milder disease, including weight loss during the early days of infection, and subsequently recovered. Overall, the Nevada isolate appeared to produce a less severe disease phenotype than the Wyoming isolate, although the difference was not statistically significant.

Despite high respiratory tract shedding, genotype D1.1 viruses failed to transmit between hamsters through either direct-contact or airborne routes. This finding emphasizes the distinction between detection of virus in respiratory swabs and successful transmission. A recent study using the ferret model demonstrated variable direct-contact transmission efficiency among mammalian-origin HPAI H5N1 D1.1 viruses^19^. Importantly, the same Nevada isolate evaluated in our study, A/Nevada/10/2025, transmitted to all direct-contact ferrets. Donor ferrets infected with A/Nevada/10/2025 shed comparatively lower levels of infectious virus in oral swabs than donor hamsters in our study but showed higher viral shedding in nasal washes, suggesting that nasal shedding may be an important determinant of transmission.

Whole-body plethysmography showed that progression to a severe respiratory phenotype was accompanied by alterations in respiratory parameters, including reduced respiratory rate, increased tidal volume, and changes in inspiratory and expiratory timing. Animals with severe respiratory phenotype also had increased viral shedding in respiratory swabs; however, this did not result in an increase in viral RNA detected in air. A recent study in ferrets investigated association between airborne shedding of HPAIV H5N1 and transmission efficiency, and indicated airborne-transmissible H5N1 viruses exhibit high replication in the URT and fast release in the air^34^. These results suggest that the relatively low levels of viral RNA detected in air samples in our study may have contributed to the absence of transmission.

The absence of transmission in hamsters is important in the context of the successful establishment and spread of H5N1 viruses in dairy cattle, highlighting the host-dependent nature of H5N1 transmission. Although these viruses have demonstrated the capacity for transmission among cattle, sustained human-to-human transmission has not been documented, and the D1.1 viruses evaluated here similarly showed no detectable transmission in hamsters^5,35^. Syrian hamsters continue to represent a valuable model for evaluating H5N1 virus pathogenesis^20,36–38^. Infected animals developed many features that resemble severe infection in humans, including respiratory disease, altered respiratory function, and inflammatory responses. Further investigation into why these HPAI H5N1 viruses show limited or no transmission in hamsters may provide important insights into the host and viral determinants of mammalian transmission.

Our study has several limitations. In the present study, transmission was assessed during the early stages of infection using a 48-hour exposure window. Whether extending the exposure window into later stages of infection, when respiratory alterations and nasal shedding become more pronounced, influences transmission remain unknown and warrants further investigation. In addition, characterization of early host immune responses following infection may provide insight into the mechanisms that contribute to disease progression and potentially restrict transmission in this model.

In conclusion, genotype D1.1 HPAI H5N1 viruses are pathogenic in Syrian hamsters but fail to transmit under the tested conditions. Disease severity was associated with high virus replication, shedding, altered breathing patterns, and robust inflammatory responses, whereas transmission remained absent despite high oral virus shedding in donor animals. Continued surveillance and experimental characterization of emerging HPAI viruses remain essential for assessing pandemic risk and identifying viral adaptations that could increase transmission potential.

## Methods

### Ethics statement

All animal studies were reviewed and approved by the Institutional Animal Care and Use Committee at Rocky Mountain Laboratories, NIH. Animal studies were performed in an Association for Assessment and Accreditation of Laboratory Animal Care, International-accredited facility in accordance with the Guide for the Care and Use of Laboratory Animals, the Animal Welfare Act, U.S. Department of Agriculture regulations, and the U.S. Public Health Service Policy on Humane Care and Use of Laboratory Animals.

This study was conducted following review and approval by the NIH Rocky Mountain Laboratories (RML) Institutional Biosafety Committee (IBC) and the NIH Dual Use Research of Concern-Institutional Review Entity (DURC-IRE). The proposed work was determined not to meet the U.S. Government criteria for Dual Use Research of Concern (DURC) or Enhanced Potential Pandemic Pathogens (ePPP). All experiments involving infectious HPAI H5N1 viruses were performed in biosafety level 4 (BSL-4) containment.

All procedures involving infectious materials were performed in approved BSL-4 laboratory facilities in compliance with institutional biosafety requirements.

### Virus and cells

A/Wyoming/01/2025 (EPI_ISL_19749443) and A/Nevada/10/2025 (EPI_ISL_19726293) were obtained from Centers for Disease Control and Prevention, USA. Virus stocks were sequenced and no changes were found compared to the reference sequence.

MDCK cells were used to generate viral stocks. Minimum essential medium (MEM) containing 1 mM L-glutamine, 20 mM HEPES, 50 U/mL penicillin, 50 μg/mL streptomycin, and 4 μg/mL TPCK-treated trypsin was used as virus infection media. Maintenance of MDCK cells was carried out in MEM supplemented with 10% FBS, 1 mM L-glutamine, 20 mM HEPES, 50 U/mL penicillin, and 50 μg/mL streptomycin. Viral growth kinetics were conducted using HTB cells (Cell Biologics, Cat. No. HM-6033). Cells were cultured and maintained in accordance with the supplier’s recommended protocols.

### Replication Kinetics

HTB cells were grown to 80-90% confluency in 6 well plates and inoculated either with Wyoming or Nevada isolates at 0.001 MOI. Infections were carried out for 1 hour at either 37 °C or 33 °C with 5% CO₂, with gentle rocking every 15 minutes. After incubation, the inoculum was removed, and cells were washed thrice with DPBS and replaced with fresh media. At 1, 24, 48, 72, and 96 hours post inoculation, the supernatants were collected and virus titers were determined using TCID_50_ assay on MDCK cells.

### Animal studies

#### 1. Survival study

Syrian hamsters (n=6; 3 male and 3 female; 4-6 weeks old; Envigo) were infected with either the Wyoming or Nevada virus isolate. Animals were inoculated i.n. with 10⁴ TCID₅₀ of virus suspended in 40 µL sterile DMEM. Following inoculation, animals were monitored daily for changes in body weight and clinical signs. Nasal and oropharyngeal swabs were collected daily. Animals were monitored for survival until 21 dpi. On day 21, animals were euthanized, and blood samples were collected.

#### 2. Transmission study

Custom designed transmission cages were used. Cages were divided by 3D-printed perforated plastic dividers to allow airflow from the inoculated to the naïve hamster but prevent direct contact and fomite transmission. Donor hamsters (n = 8, 4 male and 4 female) were inoculated i.n. with 10^4^ TCID_50_ of each HPAIV H5N1 isolate. On 1 dpi, donors were placed on one side of the cage together with the naïve contact sentinels (n=8). Likewise, one naïve animal was placed on the other side of the cage and served as the airborne sentinel (n=8). The divider placed between the cage allowed continuous airflow from the infected animal to the naïve airborne sentinel. ALPHA-dri bedding was used to minimize fomite transmission. Hamsters were cohoused for 48 h and were rehoused singly into regular rodent cages. On 4 dpi, donors were euthanized. Tissue and blood samples were collected. Oropharyngeal and nasal swabs were collected during the study. On 21 dpe, sentinels were euthanized, and blood samples were collected.

#### 3. Whole-body plethysmography

Respiratory function was longitudinally assessed in 16 Syrian hamsters (8 male and 8 female, 4-6 weeks old) using whole-body plethysmography (Buxco Electronics Ltd., USA). Animals were monitored before and after infection with H5N1 Wyoming isolate (i.n. with 10^4^ TCID_50_). Hamsters were weighed and oropharyngeal swabs were taken daily. Plethysmography measurements were taken daily from 2 days before infection through 7 dpi. Animals were allowed to acclimatize to the plethysmography chamber for 5 minutes before respiratory measurements were recorded, and measurements were collected for 10 minutes without anesthesia. Pre-infection respiratory measurements obtained on days -2, -1, and 0 were averaged for each animal to establish the individual baseline. Respiratory parameters were presented as fold change relative to each animal’s individual baseline. Body weight and clinical signs were monitored throughout the study. Sera were collected either at the disease endpoint or at the study endpoint (7 dpi).

### Virus titration

Infectious virus in swab, tissue and supernatant samples was quantified by endpoint titration on MDCK cells. Tissue samples were weighed and homogenized in 1 mL of medium using a TissueLyser II (Qiagen). Ten-fold serial dilutions of swab and supernatant samples were inoculated onto MDCK cells grown in 96-well plates and incubated for 3 days at 37°C with 5% CO₂. For tissue samples, ten-fold serial dilutions were inoculated onto MDCK cells and incubated for 1 h at 37 °C with 5% CO₂. After 1 h, plates were washed twice and fresh medium was added and incubated for 3 days at 37°C with 5% CO₂.

Infectious virus was determined by a standard hemagglutination (HA) assay using 0.33% turkey red blood cells (Innovative Research) washed and diluted in PBS. Briefly, 25 µL of culture supernatant was mixed with 75 µL of red blood cell suspension and incubated for 1 hour at 4°C. Wells were scored for hemagglutination, and virus titers were calculated using the Spearman-Kärber method.

### RT-qPCR

RNA was extracted from swabs and blood using a QiaAmp Viral RNA kit (Qiagen) according to the manufacturer’s instructions. Viral M gene-specific primers, Forward primer: AAGACCAATCCTGTCACCTCTGA, Reverse primer: CAAAGCGTCTACGCTGCAGTCC and Probe: FAM-TTTGTGTTCACGCTCACCGTGCC-TAMRA (Integrated DNA Technologies) were used for the detection of viral RNA. 5 μl of RNA was tested using the TaqMan Fast Virus One-Step Master Mix (Applied Biosystems) and the QuantStudio 3 Flex Real-Time PCR System (Applied Biosystems) according to the manufacturer’s instructions. Dilutions of influenza RNA standards with known genome copies were run in parallel to prepare a standard curve and calculate copy numbers/mL. The detection limit for the assay was 5 copies/reaction, and samples below this limit were considered negative.

### Enzyme-linked immunosorbent assay

Nunc MaxiSorp flat bottom 96-well plates (ThermoFisher Scientific) were coated with 50 ng in 50 µL/well of influenza A H1N1 A/California/07/2009 Nucleoprotein (NP) protein (SinoBiological) and incubated overnight at 4°C. Next day, the plates were blocked with 100 µL of casein in PBS (ThermoFisher Scientific) for 1 hour and incubated with serially diluted hamster sera (1:100-1:512000, in duplicate) for 1.5 h at room temperature. Immunoglobulin G (IgG) antibodies were detected by using affinity-purified polyclonal antibody peroxidase-labelled anti-hamster IgG (Seracare) at a dilution of 1:2500 in casein followed by 3,3′,5,5′-Tetramethylbenzidine 2-component peroxidase substrate (Seracare) and stop solution (Seracare). The optical density at 450 nm (OD450) was measured. Serological analysis of samples from the transmission study was performed at a 1:100 dilution. The threshold for positivity was determined as the average plus three times the standard deviation of the negative control hamster sera.

### Cytokine assay

Cytokine and chemokine concentrations, including IL-2, IL-4, IL-6, IL-10, IFN-γ, MCP-1, MIP-1α, TNF-α, and VEGF, were measured in 4 dpi serum samples using the Hamster Cytokine 9-Plex Panel for the Luminex™ platform according to the manufacturer’s (Ampersand biosciences) instructions. Cytokine levels were categorized relative to assay-specific positivity cutoffs, defined as the mean plus three standard deviations of negative control hamster sera.

### Histology and immunohistochemistry

Tissues were fixed in 10% neutral buffered formalin x2 changes for a minimum of 7 days. Tissues were placed in cassettes and processed with a Sakura VIP-6 Tissue Tek on a 12-hour automated schedule, with a graded series of ethanol, xylene, and PureAffin. Embedded tissues were sectioned at 5 um and dried overnight at 42 °C before staining. Immunoreactivity was detected using Millipore Sigma Anti-Influenza A nucleoprotein antibody at a 1:12,000 dilution. Roche Tissue Diagnostics DISCOVERY Omnimap anti-rabbit HRP was used as a secondary antibody. For negative controls, replicate sections from each control block were stained in parallel following an identical protocol, with the primary antibody replaced by Vector Laboratories rabbit IgG at a 1:2500 dilution. The tissues were stained using the DISCOVERY ULTRA automated stainer (Ventana Medical Systems) with a Roche Tissue Diagnostics DISCOVERY purple kit.

Histologic lesions were categorized and scored by a board-certified veterinary pathologist. For each category, histological lesions were scored on the scale of 0 = no lesions, 1 = minimal (1-10%), 2 = mild (11-25%), 3 = moderate (26-50%), 4 = marked (51-75%), and severe (76-100%). Immunohistochemistry scoring for sections was as follows 0 = none/no positive cells; 1 = rare/few positive cells; 2 = scattered positive cells; 3 = moderate numbers of positive cells; 4 = numerous positive cells 5 = diffuse. A representative image showing the typical findings within each group was selected for the figure.

### Air sampling

Hamsters were housed individually in modified aerosol cages connected to an air pump for 7 dpi. Airflow was maintained at 30 cage changes per hour, and a 47-mm gelatin air filter was installed between each cage and the pump to collect airborne material. Filters were collected and replaced every 24 h. Each collected filter was dissolved in 5 mL of DMEM, and the presence of viral RNA was determined by qRT-PCR.

### Statistical analysis

Statistics were performed and significance was calculated as indicated where appropriate using GraphPad Prism 10 Software. p-values less than 0.05 were considered significant.

### Unsupervised Multivariate Clustering and Principal Component Analysis

To evaluate whether primary respiratory mechanics naturally stratify animals by clinical outcome without supervision or circular dependence on endpoint labels, an unsupervised multivariate analysis was conducted across days 1-4 post-infection. Fifteen hamsters with complete longitudinal WBP recordings across days 1-4 were included; one animal (H16) lacking longitudinal recordings was excluded a priori without imputation. For each animal, the 8 primary WBP parameters across days 1-4 were assembled into a 32-variable feature vector (Freq, TvB, MvB, Ti, Te, TB, PIF, and PEF at D1-D4). Each variable was centered and scaled to unit variance (z-score standardization) across animals prior to ordination and clustering.

PCA was performed on the standardized 15 x 32 plethysmography matrix using singular value decomposition (prcomp in R) to visualize global respiratory variance along the first two principal components (PC1 and PC2), accompanied by descriptive 95% t-distribution ellipses for each cluster. Unsupervised hierarchical clustering was performed on the Euclidean distance matrix of the 32 standardized features using Ward’s minimum variance criterion (hclust with method = ‘ward.D2’ in R) and partitioned into k = 2 clusters (Ward Cluster 1 and Cluster 2) to test correspondence with the binary survival outcome. As an algorithmic sensitivity analysis, k-means clustering (k = 2, 100 random initializations, fixed random seed) was performed on the same standardized matrix. Natural cluster support across candidate cluster numbers (k = 2 to 6) was evaluated using mean silhouette width (cluster package in R). Post-hoc concordance between unsupervised cluster assignments and Survival Outcome (Survivor vs. Non-survivor) was quantified using best-matched percentage agreement and the chance-corrected Adjusted Rand Index (ARI; mclust package in R). All analyses and visualizations were performed in R using the tidyverse, cluster, mclust, pheatmap, and ggrepel packages.

## Data availability

All data supporting the findings of this study have been deposited on Figshare and will be made publicly available upon acceptance. A DOI will be provided in the final published version.

## Declaration of generative AI use

The authors used ChatGPT (OpenAI) to improve the clarity and readability of the manuscript and to assist with refining and documenting code, including improving code readability and adding explanatory comments. The authors reviewed and edited all AI-assisted content, verified the manuscript, and take full responsibility for the analytical methodology, statistical procedures, interpretation of the results, and accuracy and integrity of the published article.

## Acknowledgement

This work was supported by the Intramural Research Program of the National Institute of Allergy and Infectious Diseases (NIAID), NIH. The contributions of the NIH authors are considered Works of the United States Government. The findings and conclusions presented in this paper are those of the authors and do not necessarily reflect the views of the NIH or the U.S. Department of Health and Human Services.

We thank the CDC), USA, for providing the H5N1 isolates. We are grateful to the Office of the Chief, RML, NIAID, NIH for their support within the high containment facility and the animal care staff of the Rocky Mountain Veterinary Branch, NIAID, NIH for their assistance during the study.

## Author contributions

Conceptualization: RKM; Methodology: RKM; Investigation: AW, SG, JES, FKK, TB, SvT, MO, JPS, CM, GS, NvD, EdW, RKM; Project administration: RKM; Data analysis and visualization: RKM, JRP, AZ, GS; Supervision: RKM, EdW; Writing -original draft: RKM; Writing - review & editing: all authors.

## Competing interests

All authors declare that they have no conflicts of interest.

## Notes

### Competing Interest Statement

The authors have declared no competing interest.

