## Supplemental File for "Genotype D1.1 highly pathogenic avian influenza H5N1 viruses show pathogenicity but no transmission in Syrian hamsters"

This file includes:

1. Table S1. Histology and immunohistochemistry analysis of tissue samples collected from the donor animals at 4 dpi.
2. Table S2. Cytokine levels in the sera samples collected from the donor animals at 4 dpi.
3. Figure S1. Viral RNA and infectious virus levels in swab samples in the donor animals
4. Figure S2. Survival, viremia and heat map of plethysmography parameters following infection with the Wyoming isolate.

Table S1. Histology and immunohistochemistry analysis of tissue samples collected from the donor animals at 4 dpi.

| **Histopathology** | | | | | | | | | | | | | | | | |
|---|---|---|---|---|---|---|---|---|---|---|---|---|---|---|---|---|
| **Group** | **Wyoming** | | | | | | | | **Nevada** | | | | | | | |
| **Hamster number** | **H1** | **H2** | **H3** | **H4** | **H5** | **H6** | **H7** | **H8** | **H9** | **H10** | **H11** | **H12** | **H13** | **H14*** | **H15** | **H16** |
| **Nasal turbinates** | | | | | | | | | | | | | | | | |
| Epithelial necrosis and loss | 0 | 0 | 0 | 0 | 0 | 1 | 0 | 0 | 1 | 0 | 0 | 0 | 1 | 0 | 0 | 0 |
| Neurophilic rhinitis | 0 | 1 | 1 | 1 | 0 | 0 | 1 | 1 | 1 | 0 | 1 | 1 | 0 | 0 | 0 | 0 |
| Exudate | 0 | 1 | 1 | 1 | 0 | 1 | 0 | 1 | 1 | 1 | 1 | 0 | 0 | 0 | 1 | 0 |
| **Trachea** | | | | | | | | | | | | | | | | |
| Epithelial degeneration and necrosis | ntp | 0 | 2 | 2 | 0 | 3 | 0 | 0 | 3 | 2 | 0 | 3 | 0 | 5 | 3 | 2 |
| Subacute infiltrate | | 0 | 3 | 1 | 0 | 4 | 0 | 0 | 4 | 4 | 0 | 2 | 0 | 5 | 1 | 2 |
| **Lungs** | | | | | | | | | | | | | | | | |
| Necrotizing and neutrophilic bronchiolitis | 0 | 0 | 0 | 0 | 0 | 0 | 0 | 0 | 0 | 0 | 0 | 1 | 0 | 0 | 2 | 0 |
| Interstitial pneumonia | 0 | 0 | 0 | 0 | 0 | 0 | 0 | 0 | 0 | 0 | 0 | 0 | 0 | 0 | 1 | 0 |
| Pulmonary edema | 0 | 0 | 0 | 0 | 0 | 0 | 0 | 0 | 0 | 0 | 0 | 0 | 0 | 0 | 1 | 0 |
| Alveolar leukocytes | 0 | 0 | 0 | 0 | 0 | 0 | 0 | 0 | 0 | 0 | 0 | 1 | 0 | 0 | 1 | 0 |
| Pulmonary thrombi | 0 | 0 | 0 | 0 | 0 | 0 | 0 | 0 | 0 | 0 | 0 | 0 | 0 | 0 | 0 | 0 |
| Vasculitis with subendothelial leukocytes | 0 | 0 | 0 | 0 | 0 | 0 | 0 | 0 | 0 | 0 | 0 | 0 | 0 | 0 | 1 | 0 |
| **Kidney** | | | | | | | | | | | | | | | | |
| | 0 | 0 | 0 | 0 | 0 | 0 | 0 | 0 | 0 | 0 | 0 | 0 | 0 | 0 | 0 | 0 |
| **Spleen** | | | | | | | | | | | | | | | | |
| Neutrophilic splenitis | 0 | 0 | 4 | 4 | 0 | 3 | 0 | 0 | 4 | 0 | 0 | 0 | 0 | 0 | 0 | 0 |
| Lymphocytolysis | 0 | 0 | 3 | 3 | 0 | 2 | 0 | 0 | 2 | 0 | 0 | 0 | 0 | 0 | 0 | 0 |
| **Liver** | | | | | | | | | | | | | | | | |
| Neutrophilic hepatitis | 0 | 0 | 3 | 2 | 0 | 3 | 0 | 0 | 3 | 0 | 0 | 0 | 0 | 1 | 0 | 0 |
| Hepatocellular necrosis | 0 | 0 | 2 | 2 | 0 | 2 | 0 | 0 | 2 | 0 | 0 | 0 | 0 | 0 | 0 | 0 |
| **Brain** | | | | | | | | | | | | | | | | |
| | 0 | 0 | 0 | 0 | 0 | 0 | 0 | 0 | 0 | 0 | 0 | 0 | 0 | 0 | 0 | 0 |

| **Immunohistochemistry** | | | | | | | | | | | | | | | | |
|---|---|---|---|---|---|---|---|---|---|---|---|---|---|---|---|---|
| | **Wyoming** | | | | | | | | **Nevada** | | | | | | | |
| **Hamster number** | **H1** | **H2** | **H3** | **H4** | **H5** | **H6** | **H7** | **H8** | **H9** | **H10** | **H11** | **H12** | **H13** | **H14** | **H15** | **H16** |
| **Nasal turbinates** | | | | | | | | | | | | | | | | |
| Respiratory epithelium | 0 | 2 | 3 | 4 | 0 | 2 | 0 | 2 | 2 | 2 | 2 | 0 | 3 | 1 | 0 | 2 |
| Olfactory epithelium | 0 | 0 | 3 | 2 | 0 | 0 | 0 | 3 | 0 | 0 | 2 | 0 | 2 | 1 | 0 | 0 |
| **Trachea** | | | | | | | | | | | | | | | | |
| Epithelium | ntp | 0 | 4 | 4 | 0 | 4 | 0 | 0 | 5 | 0 | 0 | 4 | 0 | 5 | 3 | 0 |
| **Lungs** | | | | | | | | | | | | | | | | |
| Alveolar macrophages | 0 | 0 | 2 | 4 | 0 | 4 | 0 | 0 | 2 | 0 | 0 | 0 | 0 | 3 | 2 | 0 |
| Bronchiolar epithelium | 0 | 0 | 2 | 2 | 0 | 0 | 0 | 0 | 0 | 0 | 0 | 0 | 0 | 4 | 2 | 0 |
| Pneumocytes | 0 | 0 | 0 | 3 | 0 | 0 | 0 | 0 | 2 | 0 | 0 | 2 | 0 | 3 | 2 | 0 |
| **Kidney** | | | | | | | | | | | | | | | | |
| Inflammatory foci | 0 | 0 | 0 | 0 | 0 | 0 | 0 | 0 | 1 | 0 | 0 | 0 | 0 | 0 | 0 | 0 |
| **Spleen** | | | | | | | | | | | | | | | | |
| Macrophages | 2 | 2 | 4 | 4 | 2 | 3 | 2 | 2 | 3 | 2 | 2 | 2 | 2 | 2 | 2 | 2 |
| **Liver** | | | | | | | | | | | | | | | | |
| Hepatocytes/biliary epithelium | 0 | 0 | 2 | 4 | 0 | 0 | 0 | 0 | 2 | 0 | 0 | 0 | 0 | 0 | 0 | 0 |
| Inflammatory foci | 0 | 0 | 5 | 5 | 0 | 5 | 0 | 0 | 5 | 0 | 0 | 0 | 0 | 0 | 0 | 0 |
| **Brain** | | | | | | | | | | | | | | | | |
| Neurons | 0 | 0 | 2 | 0 | 0 | 0 | 0 | 0 | 0 | 0 | 0 | 0 | 2 | 0 | 0 | 0 |

* Tissues collected on day 3.

Histopathology scoring: 0= no lesions, 1=Minimal (1-10%), 2=mild (11-25%), 3=moderate (26-50%), 4=marked (51-75%), 5=severe (76-100%)
IHC attachment scoring: 0=none, 1=rare/few, 2=scattered, 3=moderate, 4=numerous, 5=diffuse
ntp= no tissue present

Table S2: Cytokine levels (Picogram/mL) in the sera samples collected from the donor animals at 4 dpi.

| | **Wyoming** | | | | | | | | | | **Nevada** | | | | | | | | |
|---|---|---|---|---|---|---|---|---|---|---|---|---|---|---|---|---|---|---|---|
| | **IL-2** | **IL-4** | **MIP-1α** | **IL-10** | **TNFα** | **IL-6** | **VEGF** | **IFNγ** | **MCP-1** | | **IL-2** | **IL-4** | **MIP-1α** | **IL-10** | **TNFα** | **IL-6** | **VEGF** | **IFNγ** | **MCP-1** |
| **H1** | 11.60 | 18.91 | 3.39 | 63.67 | 4.81 | 18.09 | 55.21 | 46.76 | 101.77 | **H9** | 30.52 | 52.42 | 10.56 | 104.41 | 14.42 | 32.88 | 55.21 | 234.44 | 162.48 |
| **H2** | 11.60 | 18.91 | 3.22 | 63.67 | 4.81 | 12.25 | 55.21 | 94.05 | 101.77 | **H10** | 11.60 | 18.91 | 3.22 | 63.67 | 4.81 | 12.88 | 55.21 | 46.76 | 101.77 |
| **H3** | 21.19 | 44.33 | 13.08 | 432.17 | 15.93 | 220.34 | 141.85 | 18073.19 | 10320.59 | **H11** | 11.60 | 18.91 | 3.22 | 63.67 | 4.81 | 12.88 | 55.21 | 46.76 | 101.77 |
| **H4** | 18.12 | 24.85 | 22.15 | 493.03 | 13.59 | 441.56 | 204.72 | 10782.07 | 21692.69 | **H12** | 11.60 | 18.91 | 3.22 | 63.67 | 4.81 | 12.88 | 55.21 | 54.65 | 101.77 |
| **H5** | 11.60 | 18.91 | 3.22 | 63.67 | 4.81 | 12.88 | 55.21 | 46.76 | 101.77 | **H13** | 11.60 | 18.91 | 3.22 | 63.67 | 4.81 | 12.88 | 55.21 | 46.76 | 101.77 |
| **H6** | 15.01 | 20.56 | 9.06 | 200.54 | 10.79 | 120.08 | 77.03 | 16254.98 | 2744.11 | **H14** | No sample | | | | | | | | |
| **H7** | 11.60 | 18.91 | 3.22 | 63.67 | 4.81 | 12.88 | 55.21 | 46.76 | 101.77 | **H15** | 14.17 | 29.09 | 12.45 | 191.02 | 9.38 | 180.30 | 116.50 | 11866.24 | 10640.09 |
| **H8** | 11.60 | 18.91 | 3.22 | 63.67 | 4.81 | 12.88 | 55.21 | 46.76 | 101.77 | **H16** | 11.60 | 18.91 | 3.22 | 63.67 | 4.81 | 12.88 | 55.21 | 46.76 | 101.77 |

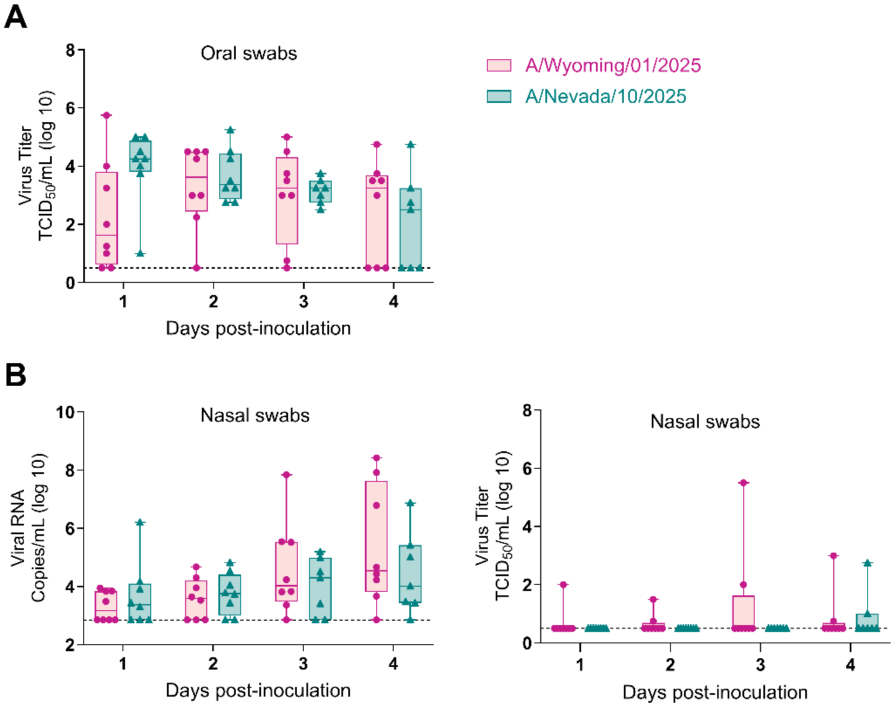


**Figure S1. (A)** Infectious virus in oropharyngeal swab samples. **(B)** Viral RNA and infectious virus levels in nasal swabs. Limit of detection for virus titers was 0.5 $\log_{10}$ $TCID_{50}$/mL and 2.9 $\log_{10}$ Copies/mL for viral RNA. Data are represented as box-and-whisker plots depicting minimum and maximum values and all individual data points are shown.

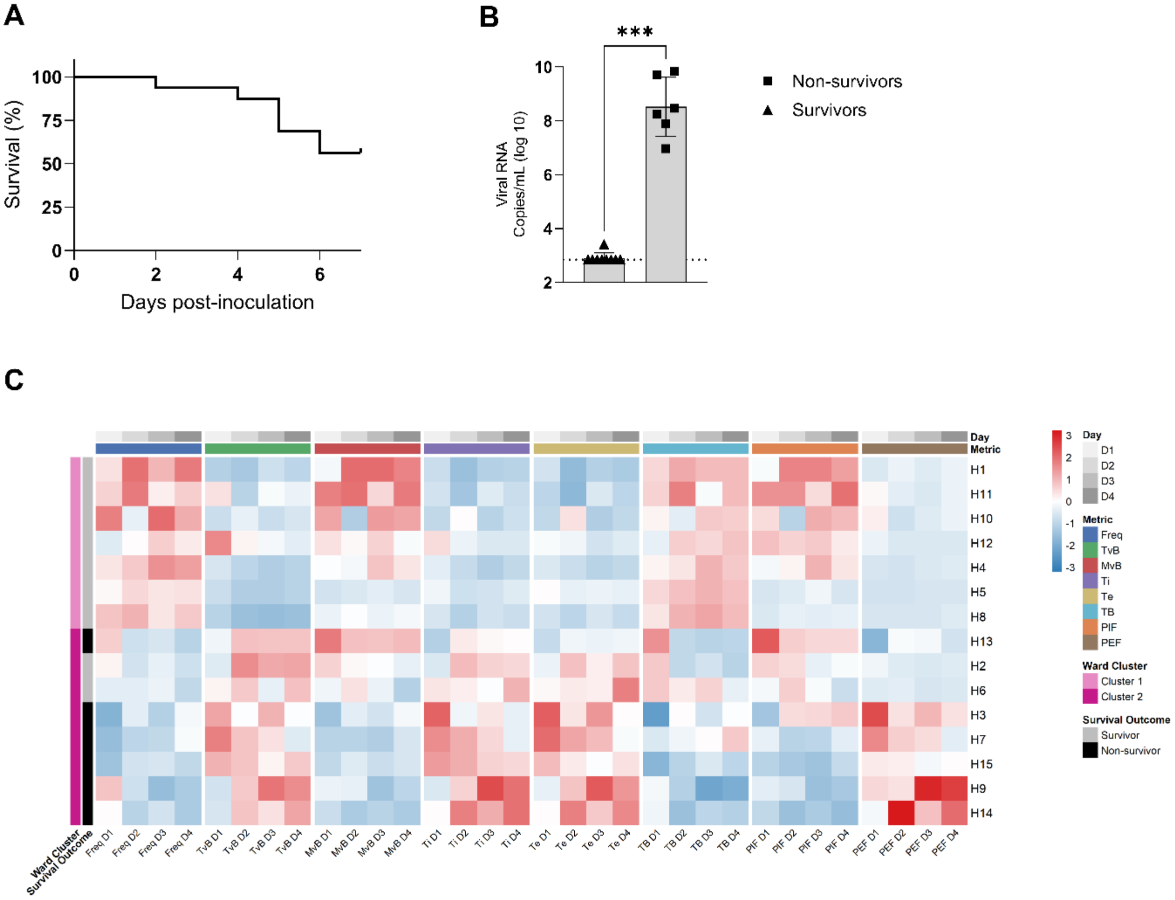



**Figure S2.** **(A)** Survival curve **(B)** Viral RNA present in the sera collected at the endpoint. Data are represented as the mean +/- standard deviation, with error bars indicating the standard deviation. Individual data points are shown. Statistical significance was assessed using the Mann-Whitney test. ***$P < 0.001$ **(C)** Heatmap of standardized (z-scored) WBP parameters across days 1-4 (32 features; columns grouped by respiratory parameter and ordered chronologically from D1 to D4) for all 15 hamsters (rows ordered by unsupervised Ward hierarchical clustering within Cluster 1 and Cluster 2). Left-hand row annotation strips display each animal's survival outcome (grey, survivor; black, non-survivor) alongside its unsupervised Ward Cluster assignment (light pink, Cluster 1; dark pink, Cluster 2). Color scale represents row/column z-scores truncated to [-3, 3] (blue, below cohort mean; red, above cohort mean).
